# The miR845 family regulates small RNA homeostasis and genomic imprinting in Arabidopsis

**DOI:** 10.64898/2026.12.21.775701

**Authors:** Armand Garcia, Jiahao Wang, Corinne Mhiri, Matthieu Simon, Marie-Angèle Grandbastien, Filipe Borges

## Abstract

The epigenetic control of transposable elements is essential for the evolution and stability of eukaryotic genomes. In flowering plants, this includes the highly abundant microRNA845 family that evolved to target specifically retrotransposons in the germline, but its functions and evolutionary impact are unclear. Here we show that miR845 functions largely beyond its predicted activity in Arabidopsis pollen, as the loss of miR845 resulted in widespread small RNA depletion and stochastic epigenetic variation, which was partially attributed to a feedback regulation with the DNA glycosylase ROS1. Strikingly, we identified potential miR845 targets within a cluster of auxin responsive factors that regulate the onset of endosperm cellularization, which were up-regulated in viable triploid seeds lacking paternal miR845. We propose that miR845 evolved to counteract retrotransposons during germline reprogramming, but was later adapted to function as a ploidy sensor in hybrid seeds.

## Introduction

In higher plants, 20- to 22-nucleotide (nt) microRNAs (miRNAs) produced by DICER-LIKE 1 (DCL1) mediate gene silencing by transcript cleavage or translational repression ^1^. Plant miRNAs have recognized roles in developmental transitions and stress responses, which is in part associated to their ability to trigger biogenesis of secondary small-interfering RNAs (siRNAs) that amplify and reinforce silencing signals both locally and systemically ^1^. After transcript cleavage, resulting aberrant RNAs may be subsequently degraded or provide template for the biogenesis of double-stranded RNAs by the RNA-DEPENDENT RNA POLYMERASE 6 (RDR6), which are then processed by DCL2 and DCL4 into 21/22-nt siRNAs. Although this pathway has been historically associated to transgene silencing, it likely evolved as a defense mechanism against viruses and transposable elements (TEs), and was later adapted to regulate expression of endogenous genes and non-coding RNAs. Ultimately, 21/22-nt siRNA biogenesis are able to initiate transcriptional silencing by directly recruiting DNA and histone methyltransferases to chromatin, as demonstrated for TEs ^2–4^. This is particularly important during reproductive transitions when potentially mutagenic TEs are epigenetically activated ^5–7^. In *Arabidopsis thaliana*, epigenetic reprogramming in the male germline requires mobile 24-nt siRNAs produced by the RNA polymerase IV (Pol IV) in anther tapetal cells, which reinforce RNA-directed DNA methylation (RdDM) in meiocytes ^7,8^. In addition, targeted DNA demethylation mediated by DEMETER (DME) and REPRESSOR OF SILENCING 1 (ROS1) in the pollen vegetative cell also seem to contribute to transgenerational epigenetic inheritance via Pol IV-dependent siRNAs ^9–13^, but its biological significance in the context of TE silencing remains poorly understood.

Among well-known miRNAs in plant genomes, the conserved miR845 family is unique in its ability to target preferentially retrotransposons ^14–16^. In *A. thaliana*, two *MIR845* genes are expressed in the shoot apical meristem and during gametophytic development ^16,17^, and their abundance comprise approximately half of all miRNAs accumulated in mature pollen ^18^. These observations suggested an important protective role against TEs in the male germline, given that predicted miR845 targets such as *ATGP1* are expressed and mobile in mutant lines lacking the RdDM pathway ^7,19^. Both miR845a and miR845b are abundant in pollen and loaded onto Argonaute (AGO) proteins that are highly expressed in reproductive cell lineages ^18,20^. Notably, the 21-nt miR845a has a 5’-C end that promotes a close association with AGO5 ^21^, which is involved in protection against vertical viral transmissions ^22,23^. This suggests that miR845 exploited the antiviral potential of AGO5 to counteract the activity of retrotransposons in the plant germline, but the role of the AGO5-miR845 complex in TE silencing is still unclear ^17^.

A previous study used a hypomorphic T-DNA mutant allele showing partial down-regulation of miR845b and depletion of TE-derived siRNAs in mature pollen ^16^. Interestingly, miR845b depletion was sufficient to alleviate interploidy hybridization barriers in the seed, also known as the triploid block response ^16^. Endosperm-based hybridization barriers are widely observed in flowering plants during interspecific and interploidy crosses ^24^, and result from disturbed dosage and expression of imprinted genes ^25^. However, is unclear if miR845 is directly associated with this response, as the general loss of paternal RdDM activity also rescues triploid seed viability ^26–28^. These studies revealed an intricate layer of epigenetic regulation in which paternal small RNAs are able to sense and control genome dosage responses in hybrid seeds, but the mechanisms are poorly understood.

## Results

### Loss of miR845 has a widespread effect on small RNA biogenesis in pollen

In order to elucidate the role of miR845 in RdDM activity, TE silencing and the triploid block response, we performed CRISPR-based mutagenesis of *MIR845* genes in the *A. thaliana* reference accession Col-0, which are located in chromosome 4 in close proximity (Supplementary Fig. 1). Two independent double mutant lines were obtained where complete loss of miR845 expression in pollen was confirmed by RT-qPCR and small RNA sequencing (Supplementary Fig. 1), and one of them was selected for downstream analysis and is hereafter designated as *mir845ab*. Comparative analysis by small RNA sequencing with wild-type (WT) Col-0 pollen revealed that loss of miR845 impacts sRNA accumulation at 5054 loci corresponding mostly to TEs (Fig. 1a-c and Supplementary Data 2), such as the *Gypsy* and *Copia* families that contain the majority of miR845 targets (Supplementary Data 1). However, as previously observed in *mir845b-1* ^16^, the list of TEs with reduced siRNA levels in *mir845ab* pollen goes largely beyond predicted miR845 targets (Fig. 1d), thus demonstrating that small RNA biogenesis and/or accumulation is strongly impaired.

**Figure 1.**
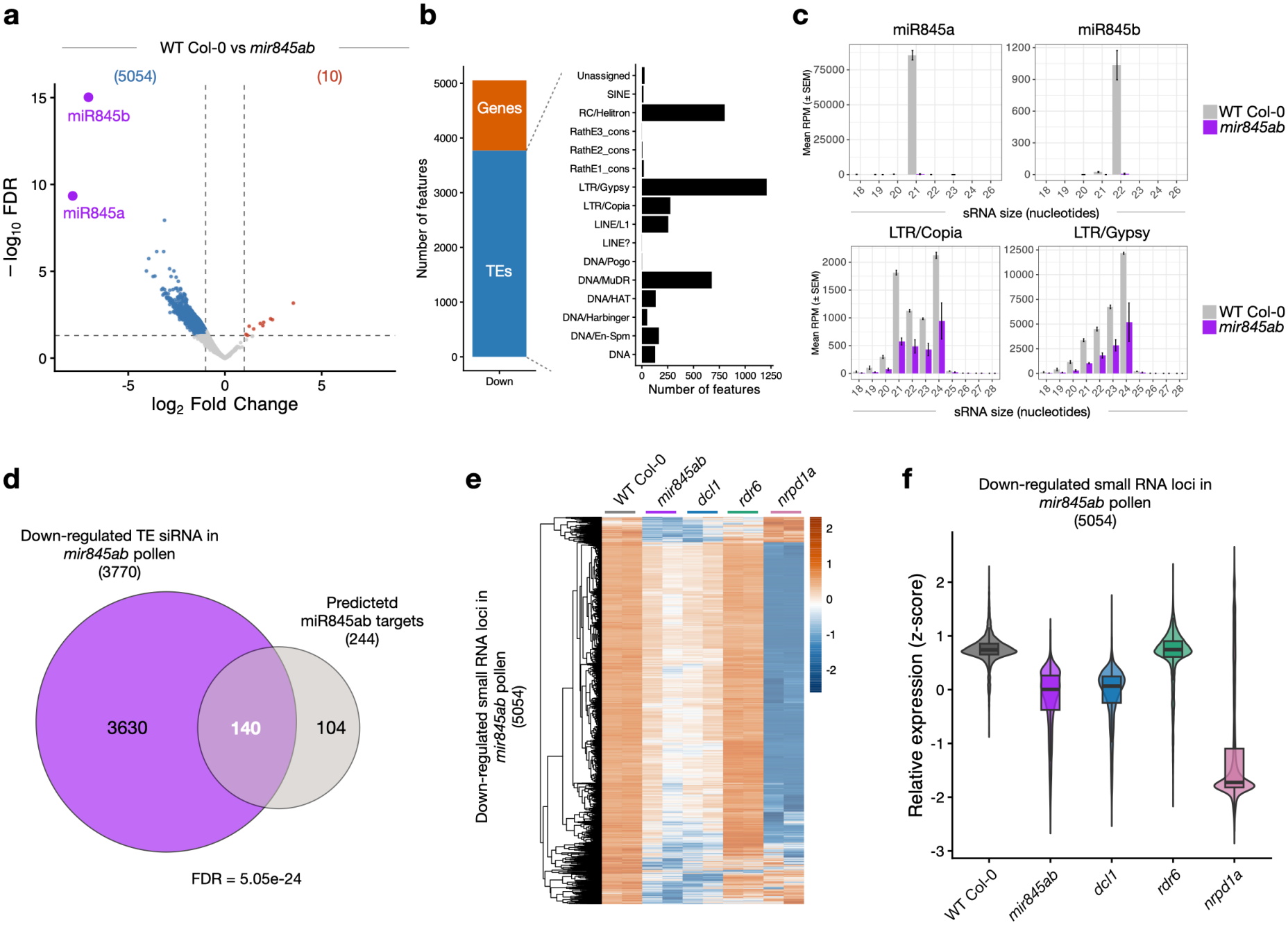
Small RNA depletion in *mir845ab* mutant pollen. **(a)** Volcano plot displays 5054 down-regulated and 10 up-regulated sRNA loci in *mir845ab* pollen, as compared to WT Col-0. Each dot represents a distinct siRNA locus, and the relationship between statistical significance (-log_10_FDR) on the y-axis and magnitude of change (log_2_ fold-change) on the x-axis, calculated by edgeR. Vertical dashed lines indicate the fold-change (FC) threshold, and the horizontal dashed line marks the statistical significance threshold of False Discovery Rate (FDR < 0.05). **(b)** Bar plot shows that TEs are over-represented among down-regulated loci. **(c)** Size distribution and normalized expression of miR845 and LTR retrotransposons in WT Col-0 and *mir845ab*. RPM -Reads Per Million, SEM - Standard Error of Mean. **(d)** Venn diagram shows that the majority of down-regulated loci are not predicted miR845 targets. Statistical significance was calculated by one-sided Fisher-s exact test with Benjamini-Hochberg correction. **(e)** Heatmap shows standardized expression levels (Z-scores) of all down-regulated siRNA loci in *mir845ab* pollen. Rows represent individual loci, and columns represent two biological replicates for each sample. Raw reads were normalized with edgeR, log2-transformed, and converted to Z-scores per locus across all samples. **(f)** Violin plot shows relative expression of significantly down-regulated siRNA loci in *mir845ab* pollen, with the width of the violin indicating the density of siRNA loci at a given expression level. Inner boxplots indicate the median (center line), interquartile range (hinges), and 95% confidence intervals (whiskers) of the dataset.

We also performed pollen small RNA sequencing of mutants in the three main small RNA pathways in *A. thaliana*, in order to investigate if down-regulated small RNAs in *mir845ab* are miRNAs (*dcl1*), RDR6-dependent siRNAs (*rdr6*) or Pol IV-dependent siRNAs (*nrpd1a*). While *rdr6* and *nrpd1a* mutant pollen were purified from homozygous plants, the *dcl1* allele is embryo lethal and mutant pollen was purified by fluorescence-activated cell sorting (FACS) from heterozygous plants carrying a GFP sensor of miR845 activity, as previously described ^16^. Strikingly, this analysis showed that down-regulated siRNA loci in *mir845ab* pollen belong to all three major small RNA pathways, despite the significantly larger overlap with Pol IV-dependent siRNAs that are the most abundant small RNA class in *A. thaliana* (Fig. 1e,f and Supplementary Fig. 2) ^1,29^. Importantly, depletion of Pol IV-dependent siRNAs was equally observed in *dcl1* mutant where miR845 was also down-regulated (Fig. 1e,f and Supplementary Fig. 2). In addition, we found 84 miRNAs significantly down-regulated in *mir845ab* pollen (Supplementary Fig. 2), showing that loss of miR845 has widespread effect in the accumulation of small RNAs produced from non-target regions.

### miR845 activity impacts the sperm cell transcriptome

The widespread effect in small RNA biogenesis in *mir845ab* pollen suggested a potentially broad impact in gene expression, given that all small RNA classes are at least partially affected.

We then performed mRNA sequencing of WT Col-0 and *mir845ab* pollen, and differential expression analysis detected 16 down-regulated and 304 up-regulated loci, with the vast majority being protein-coding genes (Supplementary Fig. 3 and Supplementary Data 3). Only four TEs from the *ATCOPIA57* and *ATCOPIA63* families were found significantly up-regulated in *mir845ab* pollen (Fig. 2a, Supplementary Data 3), which correlates with reduced siRNA levels (Fig. 2b). However, another highly expressed miR845b target in WT Col-0 pollen belongs to the *ATCOPIA36* family, and its expression is unchanged in *mir845ab* despite the loss of corresponding siRNAs (Fig. 2a,b). This resembles previous experiments showing that siRNA suppression in pollen also did not impact *ATCOPIA36* transcript levels ^13^, suggesting that miR845 and/or miR845-dependent siRNAs are not associated with canonical PTGS activity via cleavage and degradation of *ATCOPIA36* transcripts. To further support this hypothesis, we re-analyzed publicly available datasets of ribosome profiling (Ribo-seq) in Col-0 pollen and confirmed that *ATCOPIA36* was listed as a translationally repressed transcript ^30^. Strikingly, translation of *ATCOPIA36* seems to be stalled precisely where siRNAs are most abundant (Fig. 2e), strongly suggesting translational repression mediated by siRNAs.

**Figure 2.**
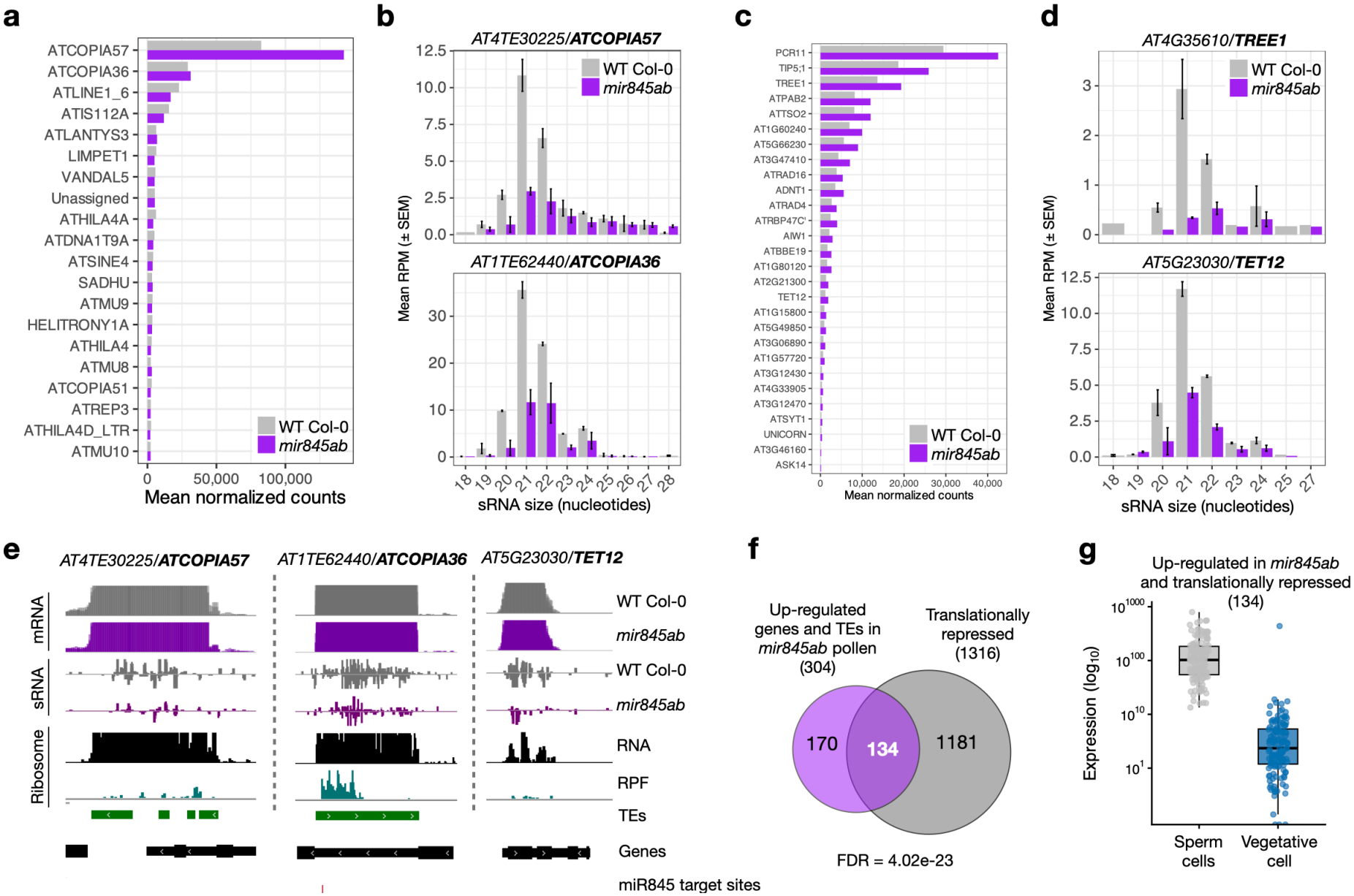
miR845 activity impacts gene expression in sperm cells. **(a)** Among the 20 most expressed TEs in WT Col-0 pollen, only *ATCOPIA57* is significantly up-regulated in *mir845ab* mutant. Mean counts for 3 replicates were normalized by DESeq2. **(b)** Size distribution and normalized expression of *ATCOPIA57* and *ATCOPIA36* siRNAs, showing depletion in *mir845ab* pollen. RPM - Reads Per Million, SEM - Standard Error of Mean. **(c)** Up-regulated genes in *mir845ab* pollen includes well-known sperm-expressed genes, such as *PCR11*, *TIP5;1*, *TREE1* and *TET12*. Mean counts for 3 replicates were normalized by DESeq2. **(d)** Size distribution and normalized expression of small RNAs mapping to *TREE* and *TET12*, showing enrichment of 21/22-nt siRNA and depletion in *mir845ab* pollen. RPM - Reads Per Million, SEM - Standard Error of Mean. **(e)** Genome browser tracks show coverage of mRNA and small RNA (sRNA) for WT Col-0 and *mir845ab* pollen, as well as ribosome profiling (RPF) of Col-0 pollen ^30^ for *ATCOPIA57*, *ATCOPIA36* and *TET12*, showing siRNA depletion and translational repression. **(f)** Venn diagram shows that approximately half of genes and TEs up-regulated in *mir845ab* pollen are translationally repressed based on ribosome profiling ^30^. Statistical significance was calculated by one-sided Fisher-s exact test with Benjamini-Hochberg correction. FDR - False Discovery Rate. **(g)** Boxplot shows that the 134 genes and TEs up-regulated in *mir845ab* pollen and translationally repressed are preferentially expressed in Col-0 sperm cells ^6^. Dots show normalized expression (log_10_) of all 134 features, and boxes indicate the median (center line), interquartile range (hinges), and 95% confidence intervals (whiskers).

*ATCOPIA57* transcripts were also depleted in the pollen translatome (Fig. 2e), as well as approximately half of all up-regulated genes in *mir845ab* mutant (Fig. 2f). Interestingly, all these genes and TEs seem to be preferentially expressed in sperm cells (Fig. 2g), suggesting an active mechanism for siRNA-mediated translational repression in this cell type, as previously proposed with artificial miRNAs ^31^. However, only 27 genes up-regulated in *mir845ab* pollen produce miR845-dependent small RNAs, including the sperm-expressed *TET12* and *TREE1* (Fig. 2c, d) ^32,33^, as well as *PCR11* and *TIP5;1* whose expression is activated by the germline-specific transcription factor DUO1 ^34^. In fact, *DUO1* expression and many other DUO1-activated genes were found significantly up-regulated in *mir845ab* pollen, suggesting that miR845 somehow contributes to the repression of this germline-specific transcriptional network. While the activation of *DUO1* in the male germline seems to require the pollen-specific transcription factor ARID1 ^35,36^, mechanisms promoting its transcriptional repression in sporophytic tissues have been also hypothesized ^37^. This includes the miR159 family that regulates expression of *MYB* transcription factors such as *DUO1* in mature pollen ^38,39^, but is still unclear if this mechanism takes place in sperm cells or in the vegetative cell. Therefore, increased expression of *DUO1* in *mir845ab* pollen could result from decrease activity of miR159 that is significantly down-regulated in this mutant (Supplementary Fig. 2c).

### miR845 target sites in epigenetically-activated TEs are removed by splicing

The transcriptome analyses showed that most miR845 targets are not deregulated in *mir845ab* pollen, perhaps reflecting the fact that most TEs remain transcriptionally silenced during epigenetic reprogramming ^5,6,40^. Therefore, we crossed *mir845ab* plants with a mutant in the chromatin remodeler DDM1 (Decrease in DNA Methylation 1) where thousands of TEs are epigenetically-activated because of the genome-wide loss of DNA and histone methylation ^41,42^. As expected, many TEs were found up-regulated in *ddm1* pollen, including 123 predicted miR845 targets (Fig. 3a, Supplementary Fig. 3a and Supplementary Data 3). Transcriptional activation was particularly pronounced at *Gypsy* retrotransposons such as *ATGP2*, *ATGP2N* and *ATGP7* that are the most strongly expressed miR845 targets in *ddm1* pollen (Fig. 3a), coinciding with an increase in 21/22-nt siRNAs that is characteristic of PTGS activity (Fig. 3b). Notably, miR845 activity is also required for biogenesis of these epigenetically-activated siRNAs in *ddm1* pollen, as their levels are significantly reduced in *ddm1/mir845ab* pollen (Fig. 3b). However, and despite the reduction in TE-derived siRNA, miR845 does not play a major role in TE expression in *ddm1*, as only one predicted target (*AT5TE65370/ATCOPIA21*) was up-regulated in *ddm1/mir845ab* (Supplementary Data 3). Intriguingly, almost complete loss of *ATCOPIA36* siRNAs was observed in *ddm1* pollen, despite remaining one of the most highly expressed TEs (Fig. 3a,b). These results provide further support to a major role of miR845 in siRNA biogenesis in pollen, and the existence of non-canonical silencing activities that are not detected by standard mRNA sequencing.

**Figure 3.**
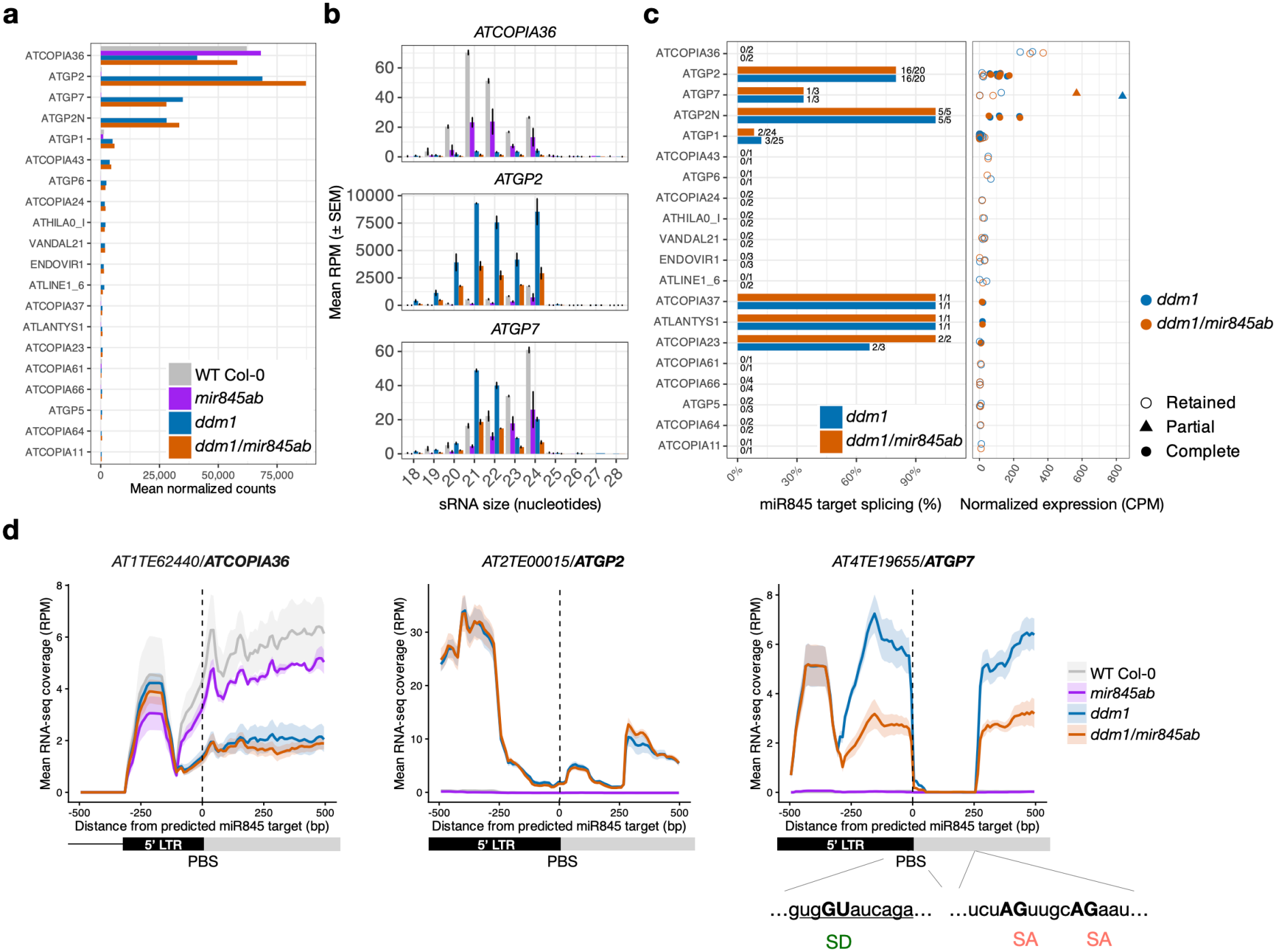
miR845 targets sites in epigenetically-activated TEs are removed by splicing. **(a)** Bar plot shows that several miR845 targets such as *ATGP2*, *ATGP2N* and *ATGP7* are epigenetically-activated in *ddm1* pollen, but their transcript levels are unchanged in *ddm1/mir845ab* mutant. Mean counts for 3 replicates were normalized by DESeq2. **(b)** Size distribution of siRNAs mapping to *ATCOPIA36*, *ATGP2* and *ATGP7* families shows enrichment of 21/22-nt siRNA in *ddm1*, which is reduced in *ddm1/mir845ab*. RPM - Reads Per Million, SEM - Standard Error of Mean. **(c)** miR845 target sites of highly abundant TE transcripts in *ddm1* pollen are frequently removed by splicing. The normalized expression levels illustrate the number of TE copies in each family, and whether miR845 target sites are retained or spliced. CPM - Counts per Million. **(d)** Metaplots show RNA sequencing coverage around miR845 target site of the most expressed elements within the *ATCOPIA36*, *ATGP2* and *ATGP7* families. A splice event is illustrated for *ATGP7*, occurring precisely at miR845 target site that contains a canonical splice donor site (GU). Part of the PBS region is underlined. RPM - Reads Per Million, SD - Splice Donor, SA - Splice Acceptor.

A close inspection of sequencing datasets in a genome browser suggested that miR845 target sites of highly abundant *ATGP2* and *ATGP7* transcripts in *ddm1* pollen were lacking read depth. As this could be indicative of RNA splicing events, we intersected the list of miR845 target sites with the splice junctions detected in the *ddm1* and *ddm1/mir845ab* transcriptomes by the STAR aligner ^43^. This analysis revealed that approximately 25% of target TEs expressed in *ddm1* and *ddm1/mir845ab* show a complete or partial removal of the miR845 target site by splicing (Fig. 3c and Supplementary Fig. 3b), which consists almost entirely of *ATGP2*, *ATGP2N*, *ATGP7*, and *ATGP1* families that comprise the most highly expressed TEs (Fig. 3a-c). Despite the lower read depth around the miR845 target site of *ATCOPIA36* (Fig. 3d), our analysis did not detect any splicing event at this region. In contrast, most *ATGP2* copies showed large splice junctions that completely removed miR845 target sites (Fig. 3d). Interestingly, another splicing event at the most expressed *ATGP7* copy (*AT4TE19655*) is located precisely at the miR845 target region at the primer-binding site (PBS), where we found a canonical splice donor site (Fig. 3d). These results strongly suggest that alternative splicing prevents miR845 from targeting TE transcripts in *ddm1* pollen. Similar observations have been described in both plants and mammalian systems ^44–46^, suggesting a conserved host defense mechanism against retrotransposons that outcompetes targeting the PBS with miR845 (in plants) or tRNA-derived fragments (in mammals) ^46,47^.

### Loss of miR845 impacts transgenerational epigenetic inheritance

Given the loss of Pol IV-dependent siRNAs in *mir845ab* pollen (Fig. 1e,f), we hypothesized that downstream RdDM activity was impaired during pollen development. The RdDM pathway is particularly strong in the vegetative nucleus (VN) after the first pollen mitosis, while sperm cells (SC) retain only residual levels of RdDM activity that seems to be established in the meiocytes ^7,9,10,48^. We then purified *mir845ab* sperm and vegetative nuclei by fluorescence-activated nuclei sorting (FANS), as well as from WT Col-0 and mutants in DNA demethylation and RdDM pathways (*dme/ros1/nrpd1*), and performed cytosine methylation analysis (CG, CHG and CHH, where H is A, C or T) by whole-genome bisulfite sequencing (WGBS). Analysis of differentially methylated regions (DMRs) revealed that the main DNA methylation pathways acting during pollen development are not significantly disturbed in *mir845ab* pollen (Fig. 4a and Supplementary Data 4). This corresponds to the patterns of CG demethylation and CHH hypermethylation in the VN that have been extensively characterized in previous studies ^9,10,12,49^. Nevertheless, pairwise comparisons between WT Col-0 and *mir845ab* revealed thousands of hypo- and hypermethylated DMRs in both cell types (Fig. 4b and Supplementary Data 4). We first focused on hypomethylated CHH DMRs in the VN, which is the expected outcome of siRNA loss in *mir845ab* pollen. DMR analysis with DNA methylation mutants confirmed the overlap with RdDM target sites that are heavily hypomethylated in *dme/ros1/nrpd1* VN and SC (Fig. 4c and Supplementary Fig. 4a,b). These results allowed concluding that miR845-dependent siRNAs reinforce RdDM activity during pollen development.

**Figure 4.**
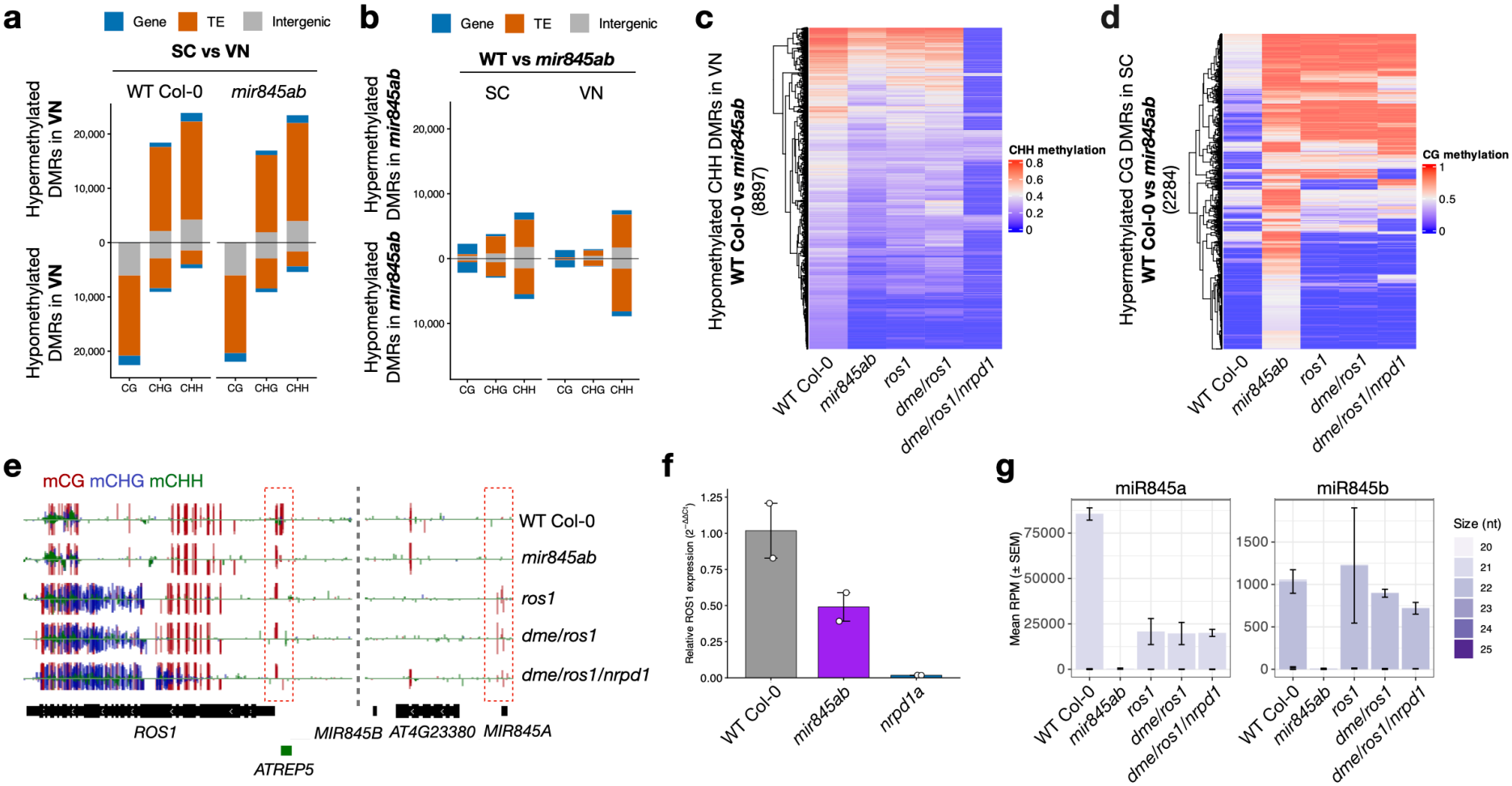
Feedback regulation of miR845 and DNA demethylation. **(a)** Bar plots show differentially methylated regions (DMRs) between sperm cells (SC) and vegetative nuclei (VN) in WT Col-0 and *mir845ab*. Upper bars show hypermethylated DMRs in VN (vs SC), and lower bars show hypomethylated DMRs in VN (vs SC). **(b)** DMR analysis between WT Col-0 and *mir845ab*. Upper bars show hypermethylated DMRs in *mir845ab* (vs SC), and lower bars show hypomethylated DMRs in VN (vs SC). **(c)** Heatmap shows loss of CHH methylation in *mir845ab* VN. Rows represent individual DMRs, and columns represent each sample. **(d)** Heatmap shows ectopic CG hypermethylation in *mir845ab* SC. Rows represent individual DMRs, and columns represent each sample. **(e)** Genome browser tracks show DNA methylation in all context at *ROS1* and *MIR845* loci, to highlight DMRs (red dashed boxes). **(f)** RT-qPCR analysis of *ROS1* expression in WT Col-0, *mir845ab* and *nrpd1a* seedlings, normalized to *ACT2*. Bars represent mean and the standard error (n=2). **(g)** Bar plots show that *miR845a* expression is down-regulated in the *ros1* mutant. RPM - Reads Per Million, SEM - Standard Error of Mean, nt - nucleotides.

Interestingly, the *ROS1* promoter is hypomethylated in *mir845ab* (Fig. 4e), precisely at the TE region where RdDM-dependent DNA methylation promotes *ROS1* expression in sporophytic tissues ^50^. This observation is consistent with reduced RdDM activity, and also explained the appearance of hypermethylated DMRs in *mir845ab* pollen, which largely overlapped with ectopic CG methylation observed in *ros1* mutants (Fig. 4d and Supplementary Fig. 4a). To test if *ROS1* expression is down-regulated in *mir845ab*, we performed RT-qPCR analysis in seedlings, as its expression in pollen is very low and not easily detected by RNA sequencing. This confirmed that *ROS1* expression is reduced in *mir845ab* seedlings (Fig. 4f), suggesting that hypomethylation at the *ROS1* promoter is stable in sporophytic tissues. Interestingly, ROS1 activity was recently associated to siRNA biogenesis via the epigenetic control of *CLASSY* (*CLSY*) genes in Arabidopsis and maize ^51^. We then hypothesized that siRNA loss in *mir845ab* pollen could be directly associated to *ROS1* down-regulation, despite the fact that *CLSY* genes were not significantly hypermethylated in *mir845ab* pollen (Supplementary Data 4). Small RNA sequencing of *ros1* pollen confirmed that siRNA biogenesis is also impaired at hundreds of loci, but not to the same level as *mir845ab*, *dcl1* and *nrpd1a* (Supplementary Fig. 4d-f). As expected, the majority of affected loci is associated to RdDM activity (Supplementary Fig. 4e,f), but several miRNAs were significantly down-regulated in *ros1* pollen as well (Supplementary Fig. 4g). Strikingly, miR845a was down-regulated in *ros1* pollen (Fig. 4g), as well as members of other know miRNA families such as miR168 and miR390 that are important regulators of small RNA pathways in plants (Supplementary Fig. 4g) ^1^. Indeed, DMR analysis of pollen nuclei in *ros1* mutants revealed ectopic CG hypermethylation at *MIR845A* (Fig. 4e), which likely explains its down-regulation in this mutant. These results suggest the existence of a positive feedback regulation between miR845 and ROS1, which impacts transgenerational inheritance of DNA methylation through the male gametophyte.

### Paternal miR845 regulates imprinted gene expression in triploid seeds

The Arabidopsis miR845 family is required to trigger interploidy hybridization barriers in triploids seeds via an unknown mechanism ^16^, although the siRNA loss in *mir845ab* pollen suggests that RdDM is involved. Given the feedback regulation between miR845, RdDM and ROS1, and the stochastic epigenetic variation observed in *mir845ab* pollen, we set out to determine whether the role of miR845 in the triploid block relies on RdDM or ROS1, or both. For this, neo-tetraploid lines of Col-0, *mir845ab*, *nrpd1a* and *ros1* mutants were generated by colchicine treatment, and stabilized across two generations. Confirmed tetraploids were then used to pollinate diploid WT Col-0 plants, where we observed that triploid seed viability in the *mir845ab* mutant was restored to similar levels to that in *nrpd1a* (Fig. 5a,b), which is substantially higher than the suppressive effect with the hypomorphic *mir845b-1* allele ^16^. In contrast, crosses with diploid pollen from *ros1* tetraploids resulted in high levels of seed collapse (Fig. 5a, b), showing that miR845 and siRNA down-regulation in *ros1* are not sufficient to rescue triploid seed viability. These results show that paternal miR845 and RdDM activities in the triploid block response are independent of *ROS1* down-regulation.

**Figure 5.**
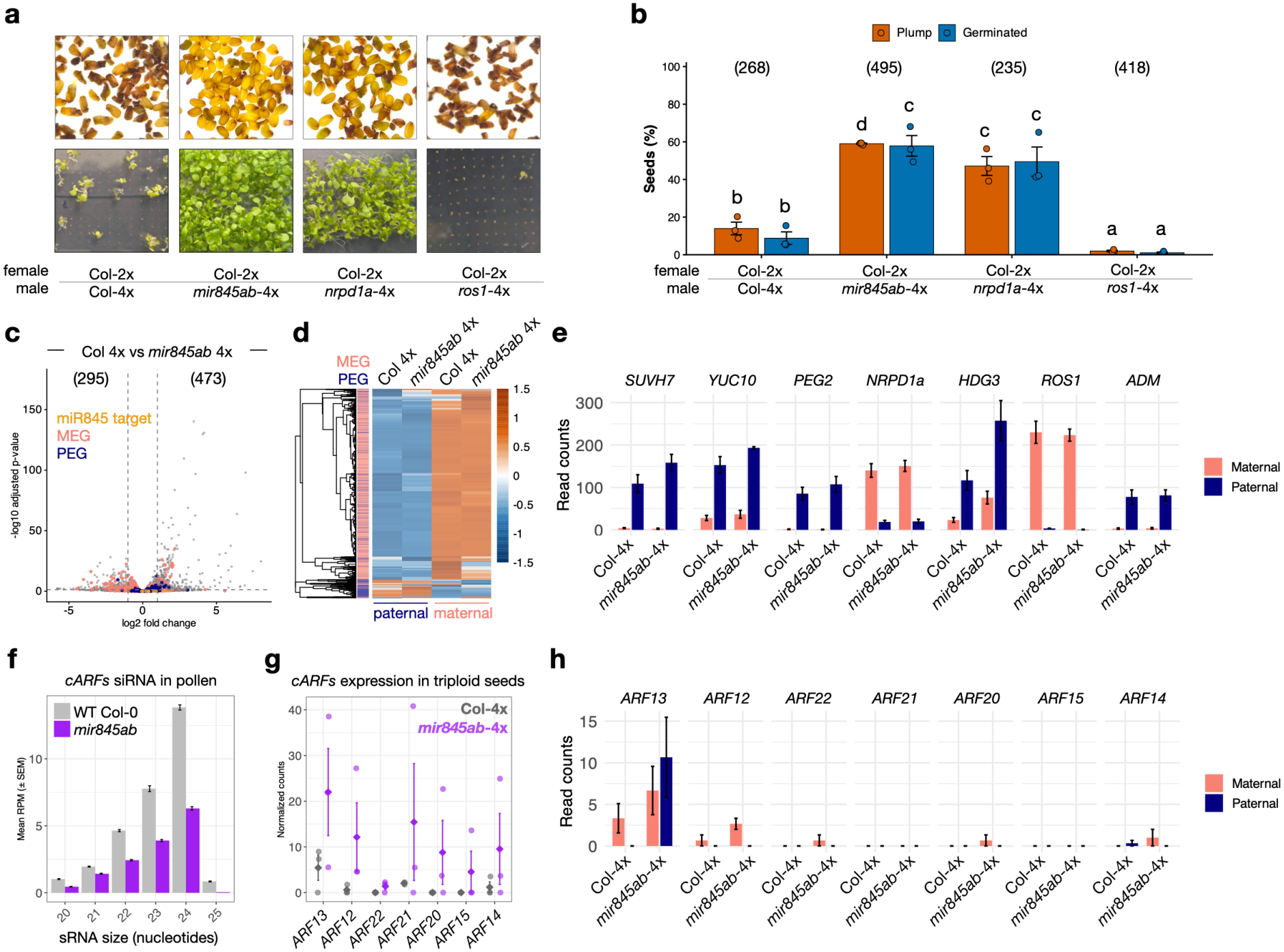
Paternal miR845 regulates imprinted gene expression in triploid seeds. **(a)** Triploid block response in crosses between diploid WT Col-0 (Col-2x) and tetraploid Col-4x, *mir845ab*-4, *nrpd1a*-4x and *ros1*-4x generated by colchicine treatment. **(b)** Seed viability was assessed by counting the number of normal seeds (plump), and by performing germination assays *in vitro*. Dots represent percentages for three replicates, bars show the mean and standard error. Statistical analysis was performed using a binomial generalized linear model (GLM), followed by a likelihood-ratio chi-square test to assess the overall genotype effect. Pairwise comparisons between genotypes were performed using estimated marginal means with Tukey adjustment for multiple testing. Different letters indicate statistically significant differences between groups (adjusted *p* < 0.05). Numbers on top of bars represent the total number of seeds analyzed for each cross. **(c)** Volcano plot displays 295 down-regulated and 473 up-regulated genes in the *mir845ab*-4x cross, as compared to Col-4x. Each dot represents a distinct genomic feature (genes and TEs), and the relationship between statistical significance (-log_10_FDR) on the y-axis and magnitude of change (log_2_ fold-change) on the x-axis, calculated by DESeq2. Vertical dashed lines indicate the fold-change (FC) threshold, and the horizontal dashed line marks the statistical significance threshold of False Discovery Rate (FDR < 0.05). miR845 targets, MEGs and PEGs are highlighted. **(d)** Heatmap shows parental expression levels of MEGs and PEGs, in Col-4x and *mir845ab*-4x. Rows represent individual loci, and columns represent parental allele for each sample. Raw reads were normalized with DESeq2, log2-transformed, and converted to Z-scores per locus across all samples. **(e)** Bar plot show read counts mapping to parental alleles of selected PEGs, *NRPD1A* and *ROS1*. Black bars show standard error. **(f)** Size distribution and normalized expression of *cARFs*, showing depletion in *mir845ab* pollen. RPM - Reads Per Million, SEM - Standard Error of Mean. **(g)** Normalized expression of all *cARFs* in Col-4x and *mir845ab*-4x crosses. Each dot represents a replicate, and the diamond and whiskers show mean and standard error, respectively. **(h)** Bar plot show read counts mapping to parental alleles of *cARFs*. Black bars show standard error.

Finally, to elucidate the role of miR845 in the context of the triploid block, we crossed male WT Col-0 and *mir845ab* tetraploids (4x) with female diploids in Ler background, and profiled the transcriptome of developing triploid seeds at 5 days after pollination (DAP) by mRNA sequencing. The Ler/Col hybridization system allowed profiling parental gene expression based on genetic polymorphisms between the two different accessions, while 5 DAP provided a developmental window prior to endosperm cellularization that minimizes major phenotypic differences between abortive (Ler/Col-4x) and viable (Ler/*mir845ab*-4x) seeds. Differential expression analysis showed that miR845 loss resulted in down-regulation of 295 genes, and up-regulation of 473 genes (log2 FC > 1 and FDR < 0.05, Supplementary Data 3). Only two up-regulated genes are predicted miR845 targets, encoding a putative polygalacturonase *PGF3* (*AT2G23900*) and a mitochondrial heat shock protein (*AT5G09590*) with unknown functions in endosperm development. In contrast, 19 TEs were found significantly up-regulated, and 6 down-regulated, but none of them are predicted miR845 targets (Supplementary Data 3). These results demonstrate that paternal miR845 activity in the early seed does not modulate the transcript levels of target TEs, similarly to what we observed in mature pollen. We then profiled imprinted gene expression, as triploid seed viability was previously associated with down-regulation of paternally expressed genes (PEGs) in epigenetic suppressors ^27,52,53^. This analysis showed that 80 maternally expressed genes (MEGs) and 8 PEGs are differentially expressed in the *mir845ab*-4x cross (Fig. 5c-e and Supplementary Data 3). Interestingly, this includes *HDG3* that was previously associated with early endosperm cellularization and seed development (Fig. 5e) ^54^. Paternally-biased expression of *HDG3* was shown to require DNA methylation at a TE fragment upstream of its transcriptional start site ^54^. However, we did not find this region in the DMR list between WT Col-0 and *mir845ab* pollen (Supplementary Data 4). In contrast to *HDG3*, other PEGs with known functions in the triploid block, such as *ADM*, *PEG2* and *SUVH7* were not significantly deregulated in *mir845ab*-4x (Fig. 5c-e), which differs from what was observed in interploidy hybridizations with other DNA methylation mutants ^27,52,53^. This likely highlights the importance of performing transcriptome analysis earlier in seed development when the expression of PEGs in the endosperm is still low, and potentially discards PEGs from the suppressive effect resulting from miR845 loss.

We found *ARF12* among the differentially expressed imprinted genes (Fig. 5g,h and Supplementary Data 3), which belongs to the *cARF* cluster of maternal regulators of endosperm development ^55^. *cARFs* are heavily methylated genes that produce Pol IV-dependent siRNAs that are depleted in *mir845ab* pollen (Fig. 5f). Notably, this cluster includes *ARF13* that is a predicted miR845b target (Supplementary Data 1), which shows increased expression of the paternal allele in the *mir845ab*-4x cross (Fig. 5g,h). As maternal expression of *cARFs* promotes endosperm cellularization in a dosage-sensitive manner ^55^, this result strongly suggests that paternal miR845 triggers triploid seed lethality by repressing expression of maternal *cARFs* in the developing seed. Based on our allele-specific analysis, this could happen directly by targeting both maternal and paternal transcripts of *ARF13*, or more indirectly via Pol IV-dependent siRNAs produced in mature pollen that have the potential to target all *cARFs* simultaneously. Taken together, these results demonstrate that miR845 regulates imprinted gene expression in triploid seeds, in a mechanism that possibly evolved independently of the proposed role in targeting the PBS of retrotransposons.

## Discussion

In plants, miRNAs are able to trigger of 21/22-nt siRNA biogenesis from target transcripts, particularly miRNAs of 22-nt in length such as miR845b ^1,29^. However, our work demonstrates that the Arabidopsis miR845 is not a canonical siRNA trigger of TE-derived siRNAs in pollen, as previously hypothesized ^16,56^. The general loss of Pol IV-dependent siRNA in *mir845ab* pollen, combined with the widespread effect in different small RNA pathways such as miRNAs (Fig. 1c,d), suggests that miR845 influences sRNA biogenesis and/or accumulation indirectly. Small RNA sequencing data showed that miR845a is highly abundant in *A. thaliana* Col-0 pollen (Fig. 1c), in a way that its loss could influence accumulation of other small RNA classes in different ways. We have discarded a potentially bias during library generation, as miR845 loss would instead favor sequencing of other small RNAs that are usually less represented in WT samples, as observed in *rdr6* and *nrpd1a* mutants where up-regulated sRNA loci are highly abundant (Supplementary Fig. 2a). Alternatively, miR845 could regulate expression of important components of small RNA pathways such as AGO4 that is a predicted miR845a target (Supplementary Data 1), although this hypothesis is not supported by our transcriptome analysis. Another possibility is that the highly abundant miR845 stabilizes AGO proteins, similarly to the way Pol IV-dependent siRNAs stabilize AGO4, AGO6 and AGO9 in the RdDM pathway ^57^, which in turn will allow the accumulation of other small RNA classes during pollen development.

One important aspect of miR845 biology is its preferential loading into AGO5, which remains a poorly characterized protein in the context of TE silencing and germline reprogramming ^8,17,18,56^. In mature pollen, AGO5 accumulates in sperm cells ^17,20,56^, where most up-regulated genes in *mir845ab* pollen are expressed (Fig. 2c). This supports the idea that miR845 activity in pollen is directly associated to AGO5 function, despite the subtle transcriptome changes in *ago5* mutants ^8,17^. We provide evidence that up-regulated genes in *mir845ab* pollen are repressed at the translational level in sperm cells (Fig. 2f,g), and some of them produce siRNAs (Fig. 2d), in a way that the miR845-AGO5 complex could be involved in translational repression in the male germline. On the other hand, we also show that miR845 target sites in TE transcripts are actively removed by splicing (Fig. 3c), suggesting that miR845 is becoming obsolete in its original role in TE silencing. This is in agreement with previous observations of natural variation in miR845 activity in *A. thaliana* accessions ^16^, which could contribute to the patterns of epigenetic variation observed in wild populations ^58–60^. In this respect, if the role of miR845 in promoting RdDM and *ROS1* expression is conserved in *A. thaliana* accessions, it is plausible that miR845 contributes to epigenetic variation in nature.

Epigenetic variation in DNA methylation and small RNA activity might ultimately define the strength of the triploid block response in natural populations. In support of this hypothesis, it was observed that triploid seeds collapse at high frequencies in the *A. thaliana* Col-0, while Ler-0 and C24 have lost the triploid block response almost completely ^61^, which coincides with reduced miR845 activity ^16^. In Col-0, loss of paternal miR845 rescued triploid seed viability to the same level as in the RdDM mutant *nrpd1a* (Fig. 5a), but is still unclear if both suppressive effects are mechanistically related. Based on our transcriptome analysis of triploid seeds, we propose that paternal miR845 triggers the triploid block by targeting directly imprinted genes in the endosperm (e.g. *ARF13*), or by boosting paternal RdDM activity to target the maternal genome and transcriptome in a dosage-dependent manner (Fig. 5g,h). In a parental conflict model, the maternally expressed *cARFs* are ideal targets for paternal small RNA, as they are dosage-sensitive regulators of endosperm cellularization ^55^. Deciphering how genetic and epigenetic variation is associated with the triploid block at a species level could provide valuable insight into the evolutionary forces driving polyploid speciation and adaptation in flowering plants.

## Materials and Methods

### Plant materials and growth conditions

The *A. thaliana* Col-0 ecotype was used for *MIR845* CRISPR-based mutagenesis experiments. Plants used for seed production, genotyping and pollen collection were grown in greenhouses under long day (LD) conditions (16h light, 8h dark). Transgenic seeds were surface sterilized with 0.1% Bayrochlore solution, washed with sterile deionized water and sowed on agar plates (0.5X MS medium, 1% sucrose, pH 5.7) supplemented with cefotaxime (250 mg/L, Duchefa). Plates were placed in a growth chamber at 23 °C, 70% humidity, 120 µE m^−2^ light with a LD photoperiod for two weeks, and seedlings were then transferred to soil and grown in greenhouse LD conditions to complete the life cycle. Other mutants alleles used in this study were *dcl1-5* (CS16069), *rdr6* (*sgs2-1*) ^62^, *nrpd1a-3* (SALK_128428), *ddm1-67* ^63^ and the *dme/ros1/nrpd1* quadruple mutant that contains the *dme-6* (GK-252E03), *ros1-3*^64^, *nrpd1a-4* (SALK_083051) and *nrpd1b-11* (SALK_029919) alleles.

### Plasmid cloning and CRISPR-based mutagenesis

Plasmid cloning was performed using GoldenBraid technology to obtain constructs containing three guides per *MIR845* gene, as well as the hCas9DsRed driven by the *RPS5a* promoter. Guides were designed to target the flanking and central regions of the *MIR845a* (189fw, 307rev and 353fw) and the *MIR845b* (496rev, 659rev, 586fw, 482fw, 510rev, 619rev) loci (Supplementary Figure 1 and Supplementary Data 6). These were firstly inserted into *pDGB3* alpha plasmids through a BsaI-HF-mediated restriction-ligation step. Subsequent assembly of the alpha modules into *pDGB3* omega plasmids was performed using BsmBI-mediated restriction-ligation. Both reactions were carried out using T4 DNA ligase and the corresponding GoldenBraid assembly protocol. Plasmids were then transformed into chemically competent *E. coli* NEB 10-beta cells following manufacturer’s instructions. Positive clones were then selected on LB Agar plates using the required antibiotic (Kanamycin for alpha plasmids and Spectinomycin for omega), IPTG and X-Gal. The process was repeated until a construct containing the three guides and the hCas9DsRed module was obtained. Final constructs were transformed into Col-0 plants by floral dipping ^65^. Two mutant alleles of *MIR845A* were first obtained (*mir845a-1* and *mir845a-2*), with deletions of 80-nt and 208-nt, respectively, over the promoter and the 5’ region. To generate a *mir845ab* double mutant, a *mir845a-2* homozygous line was transformed with a vector containing the intron-optimized *pCoCas9* complex and 6 guides targeting *MIR845b*. This led to the generation of the *mir845ab* null mutants; *mir845ab-1* carrying a cytosine insertion at the predicted Cas9 cleavage site, and *mir845ab-2* with a 9-nt deletion within the mature miRNA sequence (Supplementary Figure 1).

### RT-qPCR quantification of miRNA and gene expression

MicroRNA quantification was performed using the poly(A)-tailing method. Briefly, 0.5 to 1 µg of total RNA was incubated with 1µL of PolyA buffer (x10), 1µL ATP (Invitrogen, 10 mM) and 0.5 µL *E. coli* polyA polymerase (New England Biolabs, 5000 U/mL), for 30 min at 37°C in a thermocycler, then transferred to ice for 2 min. Subsequently, 0.5 µL of an oligodT primer containing an adapter sequence (10 µM) was added to the mix and incubated for 5 min at 65°C, before transferring again to ice for 2 min. Reverse transcription was performed with Superscript II (Invitrogen) following manufacturer’s instructions, and resulting cDNA was diluted to 1/10 before qPCR amplification. RT-qPCR quantification of gene expression in seedlings was performed on total RNA using the Vazyme HiScript III RT Supermix for qPCR following manufacturer’s instructions. List of primers provided in Supplementary Data 6.

### Fluorescence-activated nuclei sorting

Freshly harvested pollen was first suspended in a 100mM sodium phosphate buffer (pH 7) and filtered through 50uM mesh (CellTrics, Sysmex). Fluorescence-Activated Cell Sorting (FACS) was performed in a Bio-Rad S3e Cell Sorter where pollen was identified in SSC/FSC scatter plots based on their distinct size and autofluorescence. Mutant *dcl1* pollen was obtained from *dcl1-5/+* plants transformed with a GFP sensor including a 3’UTR with a miR845b target site under the *UBIQUITIN10* promoter, as previously described ^16^. Mutant pollen does not produce miR845b and GFP expression is restored, thus allowing FACS purification Supp. Figure). Pollen population was identified in SSC/FSC scatter plots, and GFP fluorescence was analyzed by excitation with a 488nm laser and detected with a 530/30 bandpass filter. For sperm and vegetative nuclei purification, freshly harvested flowers were suspended in 2 mL of Galbraith buffer (45 mM MgCl_2_, 30 mM sodium citrate, 20 mM MOPS, 0.1% Triton X-100, pH 7), vortexed for 3 min, and pollen suspension was passed through a 50 µm filter. Pollen cell wall was disrupted by vortexing with 100 µL of glass beads (Sigma G8772, 425-600 µm) for 3 min, and debris was eliminated by passing the nuclei suspension through a 10 µm filter. Sperm and vegetative nuclei were stained using 1 µL of SYBR Green (Lonza), and sorted based on distinct fluorescence intensity, as previously described ^66^.

### Pollen RNA extraction

FACS-purified pollen was concentrated by centrifugation (3 min at 6000rpm), resuspended in 400µL of Tri Reagent (Zymo), combined with 100µL of acid-washed glass beads (Sigma G8772, 425-600µm), agitated in a Retsch grinding mill (4 x 90 min, 30Hz) for 5min, and centrifuged for 2min at 15000rpm to clear pollen debris. Supernatant was transferred to a new tube, combined with 1 volume of absolute ethanol and vortexed, and RNA extraction was performed with the Direct-zol RNA MicroPrep kit (Zymo R2060) following manufacturer’s instructions.

### Small RNA sequencing and expression analysis

Small RNA sequencing was performed by BGI genomics (Hong Kong), and single-end (SE50) reads were aligned to the TAIR10 genome with Bowtie (v1.2.1.1) ^67^ using -k 1 --best and default alignment settings, and alignments were converted to sorted, indexed BAM files with SAMtools (v1.19) ^68^. Only perfectly matching reads of 18- to 28-nt were retained for downstream analysis. Reads were assigned to genomic features with featureCounts (Subread v2.0.4) ^69^. Differential expression was tested with edgeR (v4.4.2) ^70^, normalizing to the total number of 18- to 28-nt perfectly matching mapped reads, and TMM was not applied. This choice avoids the assumption of no global change between samples that small RNA mutants violate. Loci with RPM > 2 in at least two samples were kept for testing. Each comparison was a pairwise mutant vs control contrast with two biological replicates per group, selected based on the shortest euclidean distance. Loci were considered differentially accumulated at FDR < 0.05 and log2 fold change ≥ 1. Predicted miR845 target was obtained using the psRNATarget software ^71^.

### RNA sequencing and transcriptome analysis

RNA sequencing was performed by BGI genomics (Hong Kong), and paired-end (PE150) reads were aligned to the TAIR10 reference genome using STAR (v2.7.10b) ^43^. Reads were assigned to features with featureCounts (Subread v2.0.4) ^69^ in paired-end mode, using a custom SAF annotation that combines TAIR10 genes and TEs. Differential expression was assessed with DESeq2 ^72^ on raw integer counts. Size factors and dispersions were estimated with default settings, and significance was tested with the Wald test. A feature was called differentially expressed if adjusted *p*-value < 0.05 in pairwise comparisons of 3 biological replicates, and using default settings that are not filtered by fold change. To investigate the relationship between TE expression and the splicing of miR845 target sites, we combined RNA-seq expression data with splice-junction information obtained from STAR for three biological replicates of *ddm1* and *ddm1/mir845ab* genotypes. Expression levels of individual TE copies were quantified using featureCounts and normalized as counts per million (CPM). Splice junctions overlapping miR845 target regions were identified by comparing their genomic coordinates with the target intervals. Target sites were classified as ‘retained’, ‘partially spliced’, or ‘completely spliced’, depending on whether the target region was not removed, partially overlapped, or entirely encompassed by splicing event, respectively. Splicing events were considered supported when at least five uniquely mapped junction reads were detected, and the expression threshold (1 CPM in at least two replicates) was used to consider a TE copy as expressed.

### Whole-genome bisulfite sequencing and DNA methylation analysis

Bisulfite sequencing was performed by BGI genomics (Hong Kong), and methylation calling was performed on paired-end (PE150) bisulfite reads aligned to the TAIR10 genome with Bismark (v0.24.0) ^73^. PCR duplicates were removed with deduplicate_bismark, and methylation was called in all cytosine contexts (CG, CHG, CHH, where H = A, C or T) with bismark_methylation_extractor, producing per-cytosine reports. DMR calling of differentially methylated regions (DMRs) were computed separately for each context with DMRcaller ^74^, using the bins method (100 bp bins, score test, *p* < 0.01), at least 4 reads per cytosine, and context-specific thresholds: minimum number of cytosines per bin (4 in CG, 5 in CHG, 6 in CHH) and minimum methylation difference (40%, 20% and 10%, respectively). DMRs separated by less than 200-bp were merged, and those shorter than 50-bp were discarded.

### Polyploidization, triploid block quantification and statistical analysis

Three-weeks-old plants growing in greenhouse conditions were treated with varying concentrations of colchicine, 0.1% (2.5mM), 0.2% (5mM) and 0.5% (12.5mM), by placing 1-2 drops on the shoot apical meristem before floral induction. After flowering, branches were screened for bigger siliques, flowers and seeds that are characteristic of polyploidization events, and selected seeds were germinated on 0.5X MS plates and transferred to the greenhouse after 10-15 days. Ploidy was inspected by cutting cauline leaves with a razor blade in 2 mL of Galbraith buffer (45mM MgCl2, 30mM sodium citrate, 20mM MOPS, 0.1% Triton X-100, pH 7), passing the resulting nuclei suspension through a 50 µm CellTrics filter and staining with 100µL of 1/1000 diluted SYBR Green solution (LONZA Rockland Inc., USA). Fluorescence of 20,000 nuclei was assessed in a flow cytometer CyFlow Space (Sysmex). A shift in the fluorescence peaks toward higher values was interpreted as an increase in DNA content. Interploidy crosses between diploid females and tetraploid males were performed in walk-in growth chambers in LD conditions (16h light at 21°C, hygrometry 65%, 250 µmol m^−2^ s-1; 1h dusk 21°C, hygrometry 65%, 75 µmol m^−2^ s^−1^; 8h dark at 18°C, hygrometry 65%; 1h dawn at 19°C, hygrometry 65%, 75 µmol m^−2^ s^−1^). Each biological replicate consisted of 6 siliques. Abortion rate was first estimated based on seed shape and color, and germination assays were conducted on plate (0.5X MS, 0.5% Agar, 0.2% PPM-Plant Preservative Mixture, Plant Cell Technology, USA) to validate viability of triploid seeds after 10 days in culture under long day conditions (16h light, 18°C, 50µE m^−2^ s^−1^, hygrometry not controlled), 8 hours night (18°C, hygrometry not controlled).

### Allele-specific expression analysis

Diploid Ler-0 female parents were pollinated with diploid pollen from *mir845ab-2* or WT Col-0 tetraploids as control. Siliques were harvested 5 days after pollination and opened using a scalpel to extract immature triploid seeds, which were directly flash frozen before RNA extraction with the Qiagen RNeasy Plant Mini Kit following manufacturer’s instructions for the RLC buffer. Tissue disruption was performed by grinding frozen tissue with a plastic pestle in an Eppendorf tube. RNA sequencing was performed by BGI genomics (Hong Kong), and paired-end (PE150) reads were aligned to a combined Col/Ler reference genome using STAR, enabling reads to be assigned to their parental allele of origin based on allele-specific sequence differences. Allele-specific read counts were obtained from the resulting alignments based on gene models carrying the corresponding Col or Ler allele identifiers. Reads assigned to the Col and Ler alleles were subsequently separated into paternal and maternal count matrices, respectively. Differential expression between WT Col-0 and *mir845ab* samples was assessed independently for the maternal and paternal allele-specific count matrices using DESeq2, using a false discovery rate (FDR) threshold of 0.05, and a log2 fold change ≥ 1.

## Data availability

All sequencing datasets generated in this study are publicly available in the European Nucleotide Archive (ENA) under project PRJEBXXXX. Expression profiling of pollen nuclei and Ribosome profiling are available in the NCBI’s Gene Expression Omnibus under the accession numbers GSE155369 and GSE145795, respectively.

## Acknowledgments

This work was supported by the grants EpiHybrids and ReproMeth from the French National Agency of Research (ANR-19-CE120008, ANR-21-CE12-0036), and the grant EasyHybrids (Plant2Pro). We thank Hervé Vaucheret, Daniel Bouyer and Pierre Baduel for sharing several mutant lines used in this study. This work also benefited from the support of IJPB’s Plant Observatory technological platforms. The IJPB benefits from the support of Saclay Plant Sciences (ANR-17-EUR-0007). We are grateful to the genotoul bioinformatics platform Toulouse Occitanie (Bioinfo Genotoul, https://doi.org/10.15454/1.5572369328961167E12) for computing and storage resources. Genotoul was supported by the French government through the National Research Agency (ANR), as part of the France 2030 program for research infrastructure (EQUIPEX+), reference ANR-21-ESRE-0048. ChatGPT (OpenAI) was used to assist with the development and troubleshooting of bioinformatics scripts and data analysis workflows. All suggested code and outputs were independently reviewed and validated by the authors, who take full responsibility for the analyses and their interpretation.

## Author Contributions

F.B., A.G. and C.M. conceptualized and designed the study; A.G., J.W., C.M. and M.S. performed the experiments; M.A.G. contributed with materials and experimental resources; F.B. and A.G. analyzed the data; F.B. wrote the manuscript with contributions from A.G.

## Supplementary Information

**Supplementary Figure 1.**
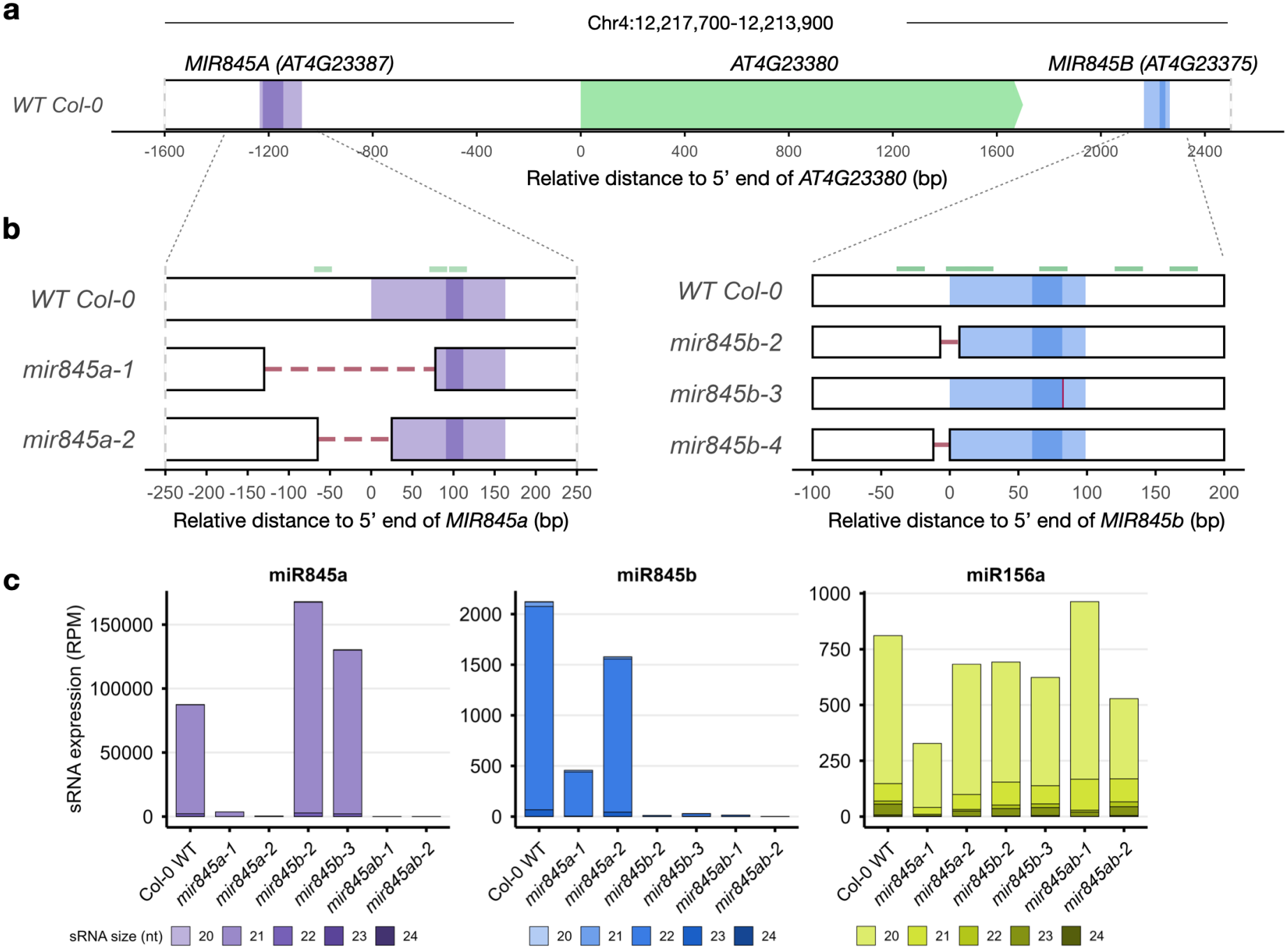
**(a)** Schematic representation of the *MIR845* locus in the chromosome 4 of the *Arabidopsis thaliana* Col-0 accession (TAIR10). **(b)** CRISPR-based mutagenesis was used to generate null alleles of *MIR845A* and *MIR845B*, which are illustrated by red lines. The positions of the guide RNAs are shown as light green bars. **(c)** Loss of miR845 expression in selected CRISPR lines was confirmed by small RNA sequencing. RPM - Reads Per Million, nt - nucleotides.

**Supplementary Figure 2.**
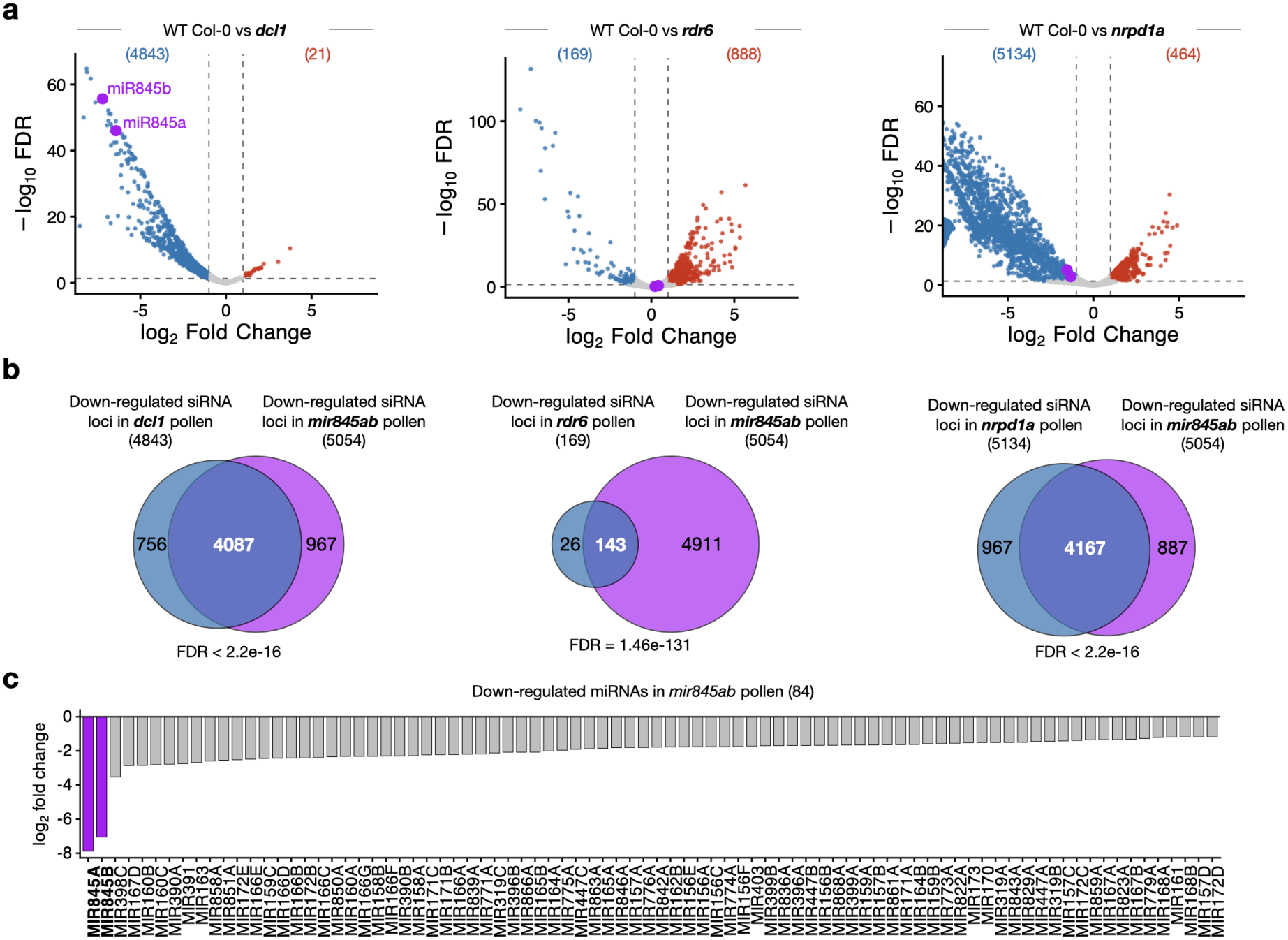
**(a)** Volcano plot displays deregulated sRNA loci in *dcl1, rdr6 and nrpd1a* pollen, as compared to WT Col-0. Each dot represents a distinct siRNA locus, and the relationship between statistical significance (-log_10_FDR) on the y-axis and magnitude of change (log_2_ fold-change) on the x-axis, calculated by edgeR. Vertical dashed lines indicate the fold-change (FC) threshold, and the horizontal dashed line marks the statistical significance threshold of False Discovery Rate (FDR < 0.05). **(b)** Venn diagrams show that the majority of down-regulated loci in *mir845ab* overlap with down-regulated loci in *dcl1* and *nrpd1a*. Statistical significance was calculated by one-sided Fisher-s exact test with Benjamini-Hochberg correction. **(c)** Bar plot shows all significantly down-regulated miRNA in *mir845ab* pollen, based on log_2_ fold-change values calculated by edgeR.

**Supplementary Figure 3.**
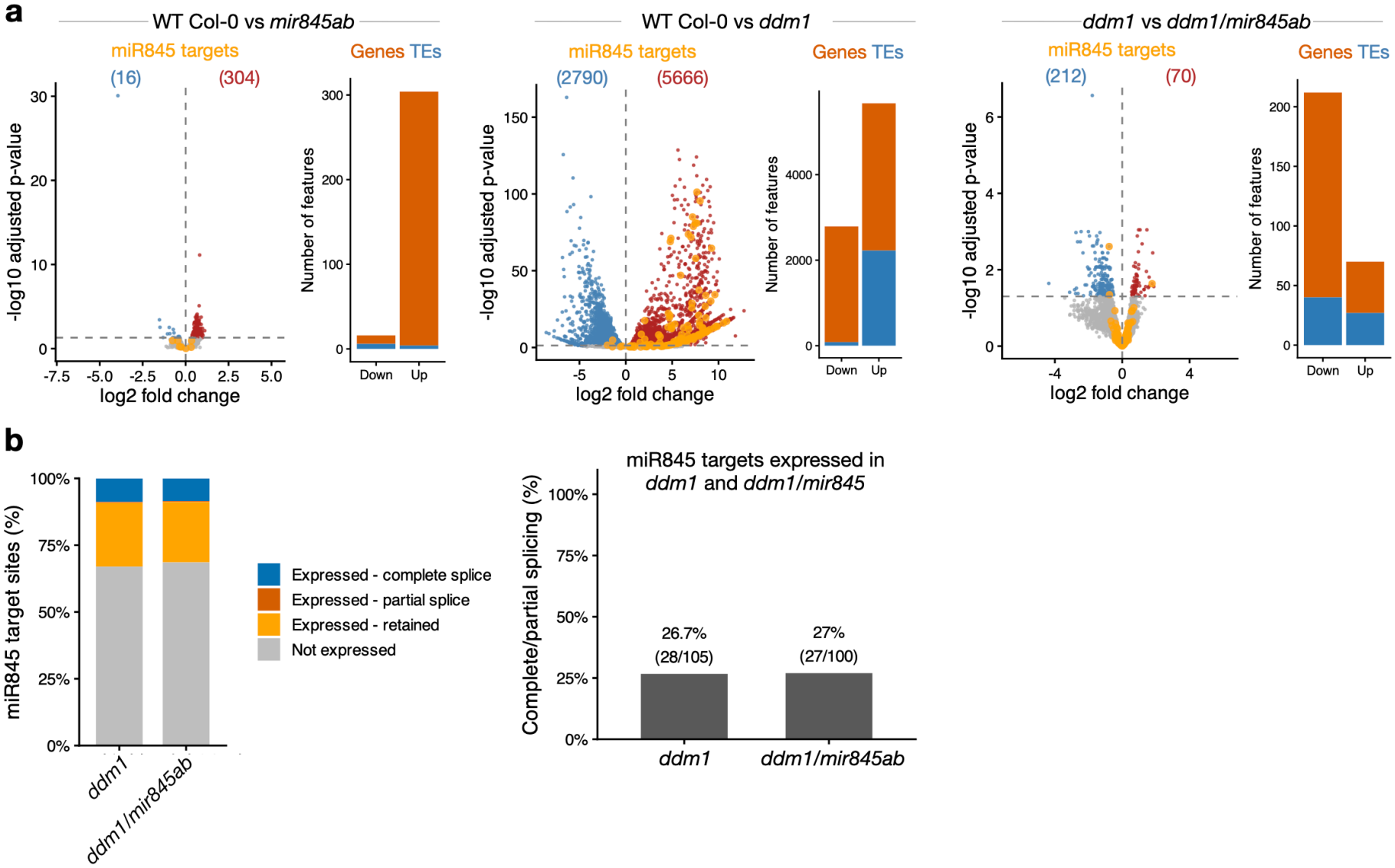
**(a)** Volcano and bar plots display deregulated genes and TEs in the *mir845ab* (vs WT Col-0)*, ddm1* (vs WT Col-0) and *ddm1/mir845ab* (vs *ddm1*). Each dot represents a distinct genomic feature, and the relationship between statistical significance (- log_10_FDR) on the y-axis and magnitude of change (log_2_ fold-change) on the x-axis, calculated by DESeq2. Vertical dashed lines indicate the fold-change (FC) threshold, and the horizontal dashed line marks the statistical significance threshold of False Discovery Rate (FDR < 0.05, fold change threshold was not applied). miR845 targets, down-regulated and up-regulated genes are highlighted. **(b)** Bar plots show the quantification of splice junctions of expressed TE transcripts in *ddm1* and *ddm1/mir845ab* pollen and overlapping with miR845 target sites

**Supplementary Figure 4.**
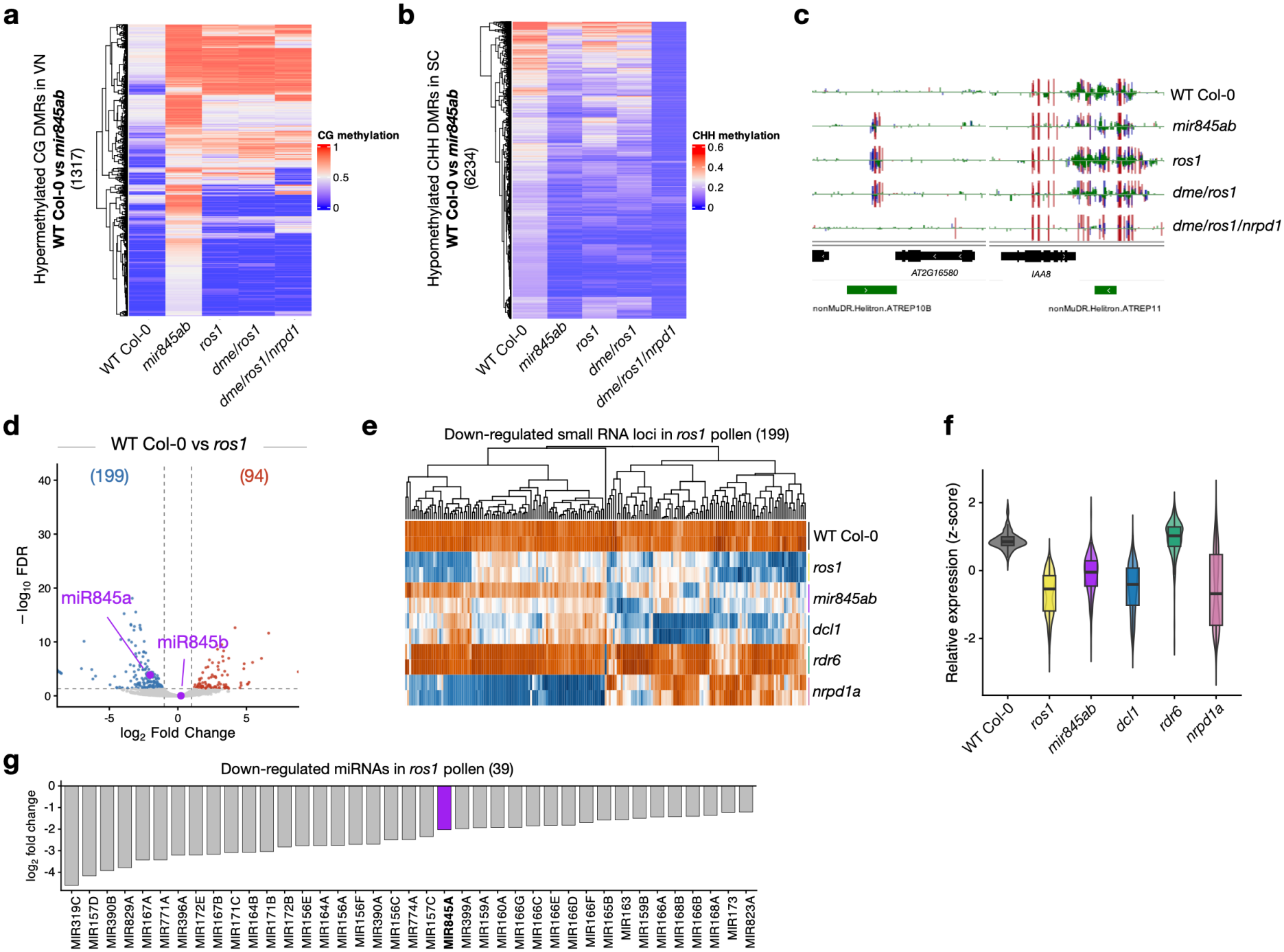
**(a)** Heatmap shows ectopic CG methylation in *mir845ab* vegetative nucleus (VN). Rows represent individual DMRs, and columns represent each sample. (b) Heatmap shows loss of CHH methylation in *mir845ab* sperm cells (SC). Rows represent individual DMRs, and columns represent each sample. (c) Genome browser tracks show DNA methylation in all contexts for selected DMRs, to illustrate ectopic CG methylation and loss of CHH methylation in *mir845ab* mutant. **(d)** Volcano plot show deregulated siRNA loci in *ros1* pollen, as compared to WT Col-0. Each dot represents a distinct genomic feature, and the relationship between statistical significance (-log_10_FDR) on the y-axis and magnitude of change (log_2_ fold-change) on the x-axis, calculated by edgeR. **(e)** Heatmap shows standardized expression levels (Z-scores) of all down-regulated siRNA loci in *ros1* pollen. Rows represent individual loci, and columns represent two biological replicates for each sample. Raw reads were normalized with edgeR, log2-transformed, and converted to Z-scores per locus across all samples. **(f)** Violin plot shows relative expression of significantly down-regulated siRNA loci in *ros1* pollen, with the width of the violin indicating the density of siRNA loci at a given expression level. Inner boxplots indicate the median (center line), interquartile range (hinges), and 95% confidence intervals (whiskers) of the dataset. **(g)** Bar plot shows all significantly down-regulated miRNAs in *ros1*, based on log_2_ fold-change values calculated by edgeR.

**Supplementary Data 1 -** miR845 target sites at genes and TEs predicted by psRNATarget using default settings ^71^.

**Supplementary Data 2 -** Differentially expressed small RNA loci in *mir845ab*, *dcl1*, *rdr6*, *nrpd1a* and *ros1* pollen. Read counts were normalized using the R package edgeR. Genes and TEs were considered differentially expressed if displaying an FDR adjusted p-value < 0.05.

**Supplementary Data 3 -** Differentially expressed genes and TEs in *mir845ab*, *ddm1* and *ddm1/mir845ab* pollen, and *mir845ab*-4x seeds. Read counts were normalized using the R package DESeq2. Genes and TEs were considered differentially expressed if displaying an FDR adjusted p-value < 0.05.

**Supplementary Data 4 -** Differentially Methylated Regions (DMRs) calculated by DMRcaller. defined as 100-bp bins containing at least 4, 5 or 6 differentially methylated CGs, CHGs or CHH, and with an absolute methylation difference of 0.40, 0.35 and 0.25, respectively. DMRs localizing within 200 bp of each other were merged and mapped to annotated features in the Arabidopsis TAIR10 genome.

**Supplementary Data 5 -** Summary of RNA sequencing and whole-genome bisulfite sequencing (WGBS). For small RNA analysis, trimmed and collapsed reads (18-30 nucleotides) were mapped to TAIR10 genome using bowtie (-v 1 --all). For WGBS libraries, mean genomic coverage and methylation percentages for CG, CHG and CHH context is presented. Cytosines covered by 3 or more reads were used to calculate methylation percentages. For RNA-seq analysis, high quality raw reads were aligned to the TAIR10 genome using STAR.

**Supplementary Data 6 -** List of the primers used in this study.

